# Whole genome sequence of Cope’s Gray Treefrog, *Dryophytes (Hyla) chrysoscelis*

**DOI:** 10.64898/2026.12.18.775256

**Authors:** Alissa M. Williams, Susan L. Balenger, Christopher J. Leary, Elizabeth Neslund, Christopher Faulk

**Author notes:** Co-first authors (Alissa M. Williams, Susan L. Balenger).

## Abstract

Cope’s gray treefrog, *Dryophytes* (*Hyla*) *chrysoscelis,* and its sister taxon, the eastern gray treefrog, *D.* (*H.*) *versicolor*, form a cryptic species complex comprised of diploids and tetraploids. This complex is a model system for studying polyploidy, sexual selection, behavior, ecology, and physiology. Despite the broad utility of this species complex for study across various biological disciplines and processes, limited genomic resources exist. Here, we present the first whole genome sequence of *D.* (*H.*) *chrysoscelis*, along with high-quality transcriptomes for both species. Together with a recently published genome of *D.* (*H.*) *versicolor*, this genome assembly stands to advance our understanding of this unique model system.

## Introduction

Cope’s Gray Treefrog (Cope, 1880), *Dryophytes* (*Hyla*) *chrysoscelis*, is a common anuran species native to the central and eastern United States and southern Canada (Figure 1 a,b). *D.* (*H.*) *chrysoscelis* forms a cryptic species complex with its sister taxon *D.* (*H.) versicolor*, the former of which is diploid (2n = 24) while the latter is tetraploid (4n = 48) (Wasserman, 1970; Bogart & Wasserman, 1972; Bogart et al., 2020) (Figure 1 b,c). Duellman et al. (2016) proposed replacing the genus designation *Hyla* with *Dryophytes* but the taxonomic status remains unresolved (see Zhang et al., 2019). Hence, we denote the traditional nomenclature parenthetically. The gray treefrog complex serves as a model system for studying mate choice and the evolution of acoustic signals (reviewed by Gerhardt & Huber, 2002) (Fig 1d). The extensive work in this realm has revealed female preferences for spectral (Gerhardt & Schul, 1999; Gerhardt, 2005a; Schrode et al., 2012; Bee, 2010; Gerhardt et al., 2007; Gupta & Bee, 2023; Bee & Kalra, 2025) and temporal (Gerhardt & Doherty, 1988; Gerhardt, 1996, 2005b; Gerhardt et al., 2000; Gerhardt & Schul, 1999; Tanner et al., 2017) acoustic properties. Such studies have provided the foundation in which to examine how selection via mate choice by females can influence the evolution of acoustic traits (Gerhardt, 1991; Gerhardt, 1996; Bee, 2008; Schwartz et al., 2001; Gerhardt et al., 2000) and “good genes” models of sexual selection (Welch et al., 1998; Doty & Welch, 2001; Welch, 2003).

**Figure 1.**
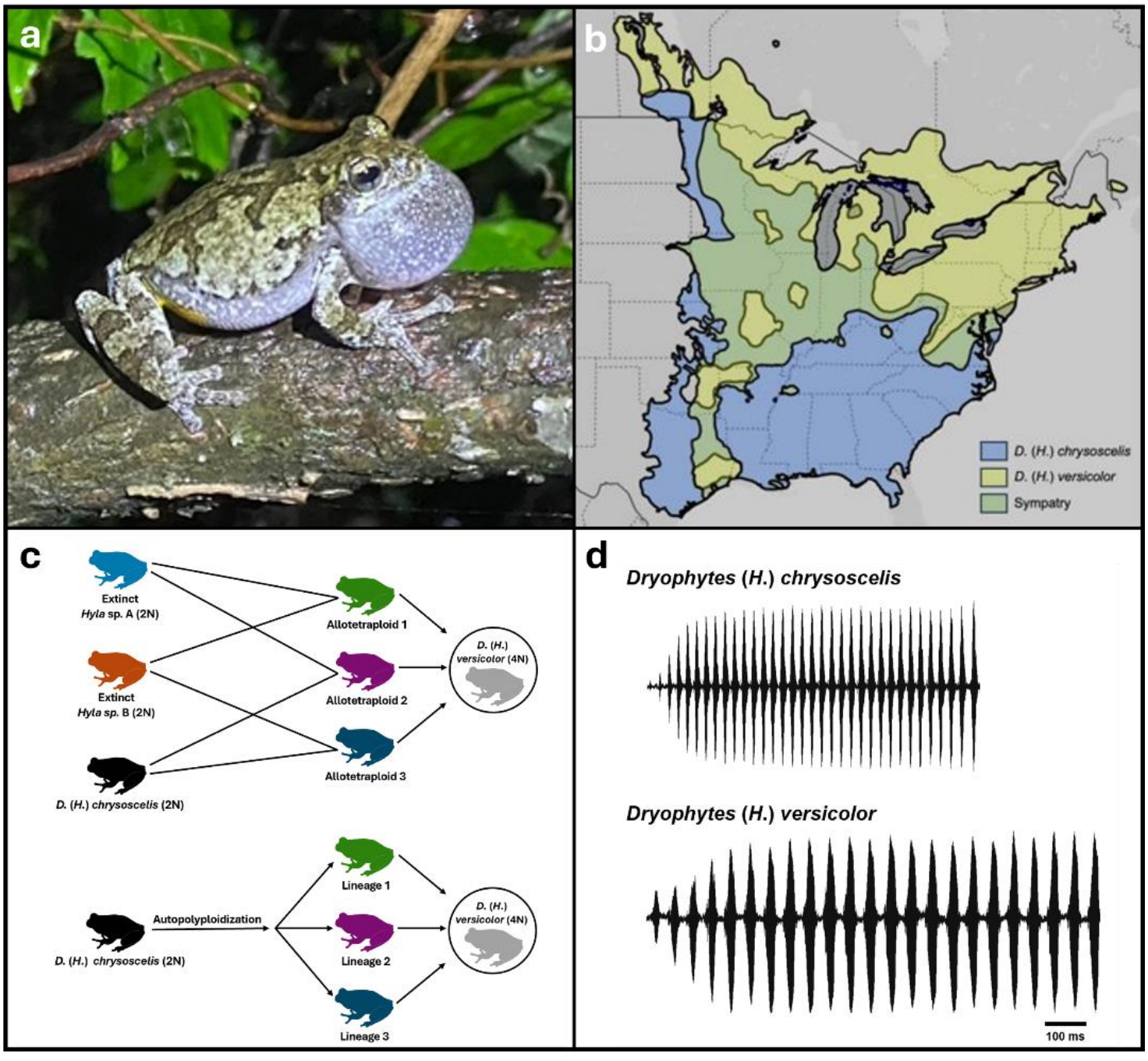
The gray treefrog species complex. a) A calling male *D. (H.) chrysoscelis* (photo credit:CJL). b) Distribution of *D. (H.) chrysoscelis* and *D. (H.) versicolor* (redrawn from maps provided by Taggart, 2023a,b). c) Proposed origins of tetraploids include allopolyploidization involving hybridization between diploid *D*. (*H.*) *chrysoscelis* and two extinct diploid treefrog species that resulted in three genetically distinct tetraploid lineages, collectively recognized as *D.* (*H.*) *versicolor* (top, based on figure provided in Vrijenhoek 2006; Ptacek et al., 1994; Holloway et al., 2006). Alternatively, a single autotetraploidization event in *D.* (*H.*) *chrysoscelis* and subsequent divergence resulted in the three recognized tetraploid lineages (bottom) (Booker et al., 2022). d) Waveform representations of the advertisement calls (truncated for clarity) of the sequenced *D. (H.) chrysoscelis* (top) and representative *D. (H.) versicolor* (bottom). The amplitude modulations of *D. (H.) chrysoscelis* calls are produced at a faster rate (approximately 40 pulses/second) and with faster rise times (reaching peak amplitude at 20% of the pulse duration). In contrast, the amplitude modulations of *D. (H.) versicolor* are produced at approximately 20 pulses/second and reach peak amplitude at 60% or more of the pulse duration (see Gerhardt & Doherty, 1988).

This species complex has also been studied extensively in the context of central auditory processing (Rose et al., 2015; Hanson et al., 2016; Gupta et al., 2020), sensory biases (Schul & Bush, 2002; Gerhardt et al., 2007; Seeba et al., 2010; Reichert & de la Hera, 2022), variation in female mate choice (Kuczynski et al., 2017; Feagles & Höbel, 2022; 2024), acoustic masking (Schwartz et al., 2000; Bee, 2008; Kuczynski et al., 2010; Ward et al., 2013; Vélez et al., 2013), character displacement (Ptacek, 1992; Gerhardt, 1994), aggressive signaling (Reichert & Gerhardt, 2011, 2013), hormonal regulation of reproductive behaviors (Gordon & Gerhardt, 2009; Ward et al., 2015; Gall et al., 2019; Baugh et al., 2021; Clapp & Reichert, 2022; Baugh, 2024; Rodriguez-Santiago et al., 2024), predator-induced behaviors and phenotypes (Resetarits Jr & Wilbur, 1989; Binckley & Resetarits Jr, 2003; McCollum & Buskirk, 1996; McCollum & Leimberger, 1997; Richardson, 2006), thermoregulatory adaptations (Schmid, 1982; Layne and Lee, 1989; Costanzo et al., 1992; Zimmerman et al., 2007; do Amaral et al., 2020; Geiss et al., 2019; Irwin and Lee, 2003), and pathogens associated with amphibian declines (Parris & Cornelius, 2004; Parris & Beaudoin, 2004; Wiley et al., 2025).

Although the gray treefrog species complex has served as a model system in which to study an eclectic mix of biological realms, limited sequence information is currently available for *D. (H.) chrysoscelis* (Ptacek et al., 1992; Holloway et al., 2006, Booker et al., 2022, 2023). Here we present a whole genome resource that has the potential to drive increased mechanistic and evolutionary understanding of the diverse processes and adaptations that have been studied in these species. We also provide high-quality PacBio Iso-Seq transcriptomes for both *D. (H.) chrysoscelis and D. (H.) versicolor*.

The anuran Family:Hylidae includes >1000 species across 52 genera (Faivovich et al., 2005; ‘AmphibiaWeb’, 2025), but only two of its members currently have chromosome-level genome assemblies available on NCBI (*H. sarda* and *Dendropsophus ebraccatus)*. Colston et al. (2025) released the genome sequences of 64 amphibian species, of which 14 are members of Hylidae, assembled with Illumina short-reads that are generally in the range of hundreds of thousands of scaffolds (of note, two of these species, represented by the genera *Agalychnis* and *Phyllomedusa*, are sometimes placed the closely allied family Phyllomedusidae). Rubio et al (2025) released a scaffold-level assembly of another hylid, *Pseudacris regilla*. Additionally, Canada’s National Platform for Genome Sequencing and Analysis released scaffold-level genome assemblies of both *D. (H.) versicolor* and *Pseudacris crucifer* in 2026. Here we take advantage of these few existing hylid assemblies to illustrate the quality of the current genome assembly and to examine its composition.

## Materials and methods

### Sample collection

A blood sample was acquired via cardiac puncture (approximately 200µl, stored on ice in RNAlater) from a single adult male *D*. (*H*.) *chrysoscelis* collected from Lafayette County, Mississippi, for genome assembly. Diploid *D.* (*H*.) *chrysoscelis* is allopatric to its tetraploid sister species, *D*. (*H*.) *versicolor*, at this site and the surrounding region (see Fig. 1b).

PacBio Iso-Seq transcriptomes were generated from tissue samples acquired from one adult male *D*. (*H*.) *chrysoscelis* and one adult male *D*. (*H*.) *versicolor* collected from Cumberland County, Virginia. Animals were euthanized via rapid decapitation and brain, liver and gonadal tissue were removed and refrigerated in RNAlater for 24h. Excess RNAlater was then removed and samples were placed in liquid nitrogen and subsequently stored at -80° C. Species identity for all sampled individuals was confirmed from analysis of vocal recordings (see Gerhardt 2005a,b; Fig 1D). Together, the genetic dataset represents a single lineage of diploid *D*. (*H*.) *chrysoscelis* and one of the three recognized lineages of tetraploid *D*. (*H*.) *versicolor* (e.g., the northeast lineage, see Ptacek et al., 1994; Holloway et al., 2006, Booker et al., 2022, 2023).

Scientific collection permits were acquired for data acquisition from Mississippi (Permit #0515241) and Virginia (Permit #3461348). All procedures were approved through the University of Mississippi IACUC (Protocol 22-002).

### DNA extraction and sequencing

Blood from a single individual frog was mixed with Zymo DNA/RNA Shield in a 1:1 ratio prior to extraction. DNA was extracted from the mixture using a Qiagen MagAttract kit (cat. 67563) following manufacturers’ instructions, with an extended final elution time of 2 hours. 4 μg of DNA was sheared with 10 passes through a 28 ga. needle prior to library prep using the LSK-114 Ligation Sequencing Kit (Oxford Nanopore Technologies), according to manufacturers’ protocol. The resulting libraries were sequenced on a P2 Solo instrument using an R10.4.1 flowcell (Oxford Nanopore Technologies).

### Genome Assembly

Raw sequencing pod5 files were base called using dorado v1.0.0 with the super accuracy “sup” model v5.0.0. DNA methylation was called simultaneously with the 5mC_5hmC,6mA flag. Draft assemblies were created using flye v2.9.5 and hifiasm v0.25.0 respectively. We moved forward with the more contiguous assembly created with hifiasm for the following stages. The draft assembly was purged of duplicate contigs using purge_dups v1.2.6 repeated twice. Next the assembly was scaffolded and gapfilled using ntLink v1.3.11. Contaminants were identified and removed using the Foreign Contaminant Screen tool from NCBI. Assembly statistics were compiled using assembly-stats. BUSCO completeness scores were calculated using the compleasm tool with the tetrapoda_odb12 database as it is faster and more detailed than the BUSCO tool.

### Repeats

Repetitive DNA composition was compiled for our assembly and comparator frog species using a *de novo* pipeline since the repeat content of tree frogs is not well represented in public databases. First, we used RepeatModeler v2.0.7 as a *de novo* repeat classifier to generate a library of repeats from the assembly. Then we used RepeatMasker v4.2.0 with this custom library to mask the repeats from the assembly and generate a summary report. We used the Dfam TEtools package v1.93 for all tool installation.

### Methylation

DNA methylation was calculated at the basepair level by summing the methylated and unmethylated cytosines on both strands at every CpG position in the genome using modkit v0.4.1. Global methylation was calculated by summing all methylated and unmethylated CpG sites across the genome using awk.

### Mitochondrial phylogeny

The mitochondrial genome was extracted and assembled from the raw read dataset using MitoHiFi v3.2.3. Related frog species’ mitogenomes were downloaded from NCBI. The phylogenetic tree was created by aligning all mitogenomes with mafft v7.5.26, followed by tree generation using iqtree2 on default settings with 1000 bootstraps.

### Gene annotation

The assembly was annotated using GeMoMa v1.9 using annotation hints from *Dendropsophus ebraccatus* (GCF_027789765.1_aDenEbr1.pat_genomic.gff.gz). The resulting predicted proteins were assessed for BUSCO completeness with compleasm on protein mode with the tetrapoda_odb12 database.

### Comparisons to other Hylidae genomes

To compare other Hylidae genome assemblies to that of *D. (H.) chrysoscelis*, we repeated several analyses on each additional genome (*D. (H.) versicolor*, *P. crucifer, P. regilla, D. ebraccatus,* and *H. sarda)*. First, we ran compleasm on each assembly in genome mode using the tetrapoda_odb12 database. Next, we ran RepeatModeler v2.0.7 and RepeatMasker v4.2.0 from the Dfam TEtools package v1.93 on each species individually. We then used GeMoMa v1.9 to annotate each genome using *D. ebraccatus* for annotation hints and ran compleasm in protein mode on the predicted protein sequences. Note that *D. ebraccatus* genome annotation with GeMoMa was completed using itself for hints for the sake of direct comparison with the other species.

### Generation of PacBio Iso-Seq Transcriptomes

For each of the two species *D. (H.) chrysoscelis* and *D. (H.) versicolor*), RNA was extracted from three different frog tissues (liver, gonads, and brain) from one male individual. The sample was pooled from the three tissues in equal proportions based on RNA concentration. Sequencing was completed using two Sequel II 8M SMRT cells per species.

The sequencing data were processed using the standard PacBio Iso-Seq pipeline v 4.0.0 with merging of the two SMRT cells between the *refine* and *cluster* steps. To further reduce sequences representing the same transcript, CD-HIT was used to collapse sequences with at least 99% identity when the pairwise alignment covered at least 99% of the short sequence using the following parameters: *-c 0.99 -G 0 -aL 0.00 -aS 0.99 -AS 30 -M 0 -d 0 -p 1*.

BUSCO was used to estimate transcriptome completeness of both the original outputs of the Iso-Seq pipeline and the CD-HIT-collapsed versions using the reference *vertebrata_odb10*.

## Data Availability

The complete assembly including mitochondria has been submitted to NCBI under BioProject PRJNA1541434. The transcriptomes for both species have also been submitted to NCBI under BioProject PRJNA1541434 (BioSample IDs SAMN64066474 and SAMN64066475). Detailed methods are available in supplementary file S1.

## Results

### Assembly

We assembled the genome of *D. (H.) chrysoscelis* to 4.0 Gb consisting of 3279 contigs with an N50 of 2.3 Mb and a 91.22% BUSCO single-copy score (Table 1). To create the assembly, we extracted DNA from blood of a single frog (collected from Mississippi, see above) and sequenced it using long read nanopore native DNA sequencing on a PromethION instrument from Oxford Nanopore Technologies. We generated 108 Gb of reads with a N50 of 9.7 kb and average length of 7.8kb. Two assemblers were compared, flye and hifiasm, with the latter yielding a more contiguous draft which was carried forward into analysis. This assembly was purged of duplicate contigs, scaffolded, gapfilled, and cleaned of contaminants. It compares favorably in quality and BUSCO completeness to the four other frogs in the Hylidae family that have sequenced genomes. Interestingly, the genome size of diploids in this clade vary from 2.2 to 4.1 Gb, with our *D. (H.) chrysoscelis* assembly placed near the high end. *Dryophytes (H.)* versicolor, the tetraploid sister species of *D. (H.)* chrysoscelis, has a genome size of 5.3 Gb, significantly smaller than the expected size from doubling of the *D. (H.) chrysoscelis* genome. Gene prediction for *D. (H.) chrysoscelis* yielded 45,372 annotated regions with protein BUSCO completeness of 66.03% single copy, 7.50% duplicates, 5.27% fragmented, and 21.21% missing. DNA methylation was calculated to be 87.4% across all CpG sites globally, considerably higher than most vertebrates but in line with other amphibians (Faulk, 2023).

**Table 1.** Contiguity and quality statistics for Cope’s gray treefrog (*Dryophytes (H.) chrysoscelis*), the eastern gray treefrog (*Dryophytes (H.) versicolor*), the spring peeper (*Pseudacris crucifer*), the Pacific treefrog (*Pseudacris regilla*), the hourglass treefrog (*Dendropsophus ebraccatus*), and the Sardinian treefrog (*Hyla sarda*) genome assemblies.

| **D. chrysoscelis assemblies** | **Contigs** | **Scaffolds** | **Chromosomes** | **Length** | **Contig N50** | **GC(%)** | **compleasm single** | **complasm duplicate** |
|---|---|---|---|---|---|---|---|---|
| Dryophytes (Hyla) chrysocelis (flye) | 115,578 | n/a | n/a | 5,408,596,958 | 91,986 | 43.77 | 70.32% | 9.96% |
| Dryophytes (Hyla) chrysocelis (hifiasm) | 3,279 | n/a | n/a | 4,027,338,423 | 2,355,566 | 43.6 | 91.22% | 2.66% |
| **Treefrog reference assemblies** | **Contigs** | **Scaffolds** | **Chromosomes** | **Length** | **Contig N50** | **GC(%)** | **compleasm single** | **complasm duplicate** |
| Dryophytes (Hyla) versicolor | 15,442 | 7,636 | n/a | 5,319,988,209 | 669,687 | 44 | 66.60% | 22.34% |
| Pseudacris crucifer (spring peeper) | 4,530 | 1,216 | n/a | 3,975,621,427 | 2,220,017 | 44 | 86.86% | 5.94% |
| Pseudacris regilla (Pacific treefrog) | 2,616 | 1,450 | n/a | 3,600,278,088 | 7,148,760 | 43.7 | 92.57% | 1.62% |
| Dendropsophus ebraccatus (hourglass treefrog) | 3,003 | 2,200 | 15 | 2,214,937,069 | 8,808,153 | 44 | 93.38% | 1.80% |
| Hyla sarda (Sardinian treefrog) | 5,771 | 3,474 | 13 | 4,142,159,359 | 3,809,262 | 43.89 | 92.17% | 0.87% |

### Repetitive DNA

Repeats and transposons are an important component of vertebrate genomes that vary in both composition and total content within even closely related species within a clade. However, publicly available databases do not have well-characterized entries across much of Amphibia and in Hylidae in particular. For this reason, we chose to perform *de novo* identification of repeat content in our *D. (H.) chrysoscelis* genome along with comparator hylid species (Table 2). Our assembly was masked with 72.22% repeats consisting of nearly 70% transposons (TEs). Most (30%) of TEs were retroelements consisting of mostly long terminal repeats (LTRs). Another 20% of the TEs were DNA transposons with the majority being Tc1-IS630-Pogo. The remaining 18% were unclassified.

**Table 2.** Repetitive DNA content for Cope’s gray treefrog (*Dryophytes (H.) chrysoscelis*), the eastern gray treefrog (*Dryophytes (H.) versicolor*), the spring peeper (*Pseudacris crucifer*), the Pacific treefrog (*Pseudacris regilla*), the hourglass treefrog (*Dendropsophus ebraccatus*), and the Sardinian treefrog (*Hyla sarda*) for selected types of repetitive elements. Families with less than 1% prevalence in all 6 species were removed.

|  | *Dryophytes (H.) chrysoscelis* (%) | *Dryophytes (H.) versicolor* (%) | *Pseudacris crucifer* (%) | *Pseudacris regilla* (%) | *Dendropsophus ebraccatus* (%) | *Hyla sarda* (%) |
|---|---|---|---|---|---|---|
| **Retroelements** | **30.38** | **23.04** | **27.95** | **27.69** | **8.86** | **22.28** |
| LINES: | 7.48 | 9.43 | 8.86 | 9.15 | 5.04 | 8.55 |
| - L2/CR1/Rex | 2.38 | 2.62 | 2.53 | 2.24 | 1.68 | 1.78 |
| - L1/CIN4 | 2.07 | 2.39 | 2.85 | 3.82 | 1.76 | 1.75 |
| LTR elements: | 22.66 | 11.84 | 18.10 | 17.89 | 3.65 | 13.57 |
| - Gypsy/DIRS1 | 9.82 | 3.97 | 7.47 | 9.83 | 2.43 | 9.16 |
| - Retroviral | 3.24 | 0.76 | 0.48 | 1.34 | 0.41 | 0.98 |
| **DNA transposons** | **20.54** | **27.00** | **17.90** | **11.24** | **4.83** | **14.58** |
| - Hobo-Activator | 4.75 | 10.06 | 2.56 | 1.48 | 1.05 | 2.83 |
| - Tc1-IS630-Pogo | 14.42 | 13.63 | 12.99 | 8.58 | 3.25 | 11.18 |
| - PiggyBac | 0.47 | 2.14 | 0.49 | 0.47 | 0.02 | 0.39 |
| **Unclassified** | **18.68** | **21.71** | **24.34** | **28.43** | **44.14** | **32.89** |
| **Total retroelements** | **69.87** | **71.75** | **70.19** | **67.51** | **57.92** | **69.97** |
| **Genome size (Gb)** | **4.0** | **5.3** | **4.0** | **3.6** | **2.2** | **4.1** |

Total repeat content across the six species of Hylidae we examined (including *D. (H.) chrysoscelis*) ranged from 57.92 – 71.75%. This percentage was highly correlated (R^2^ = 0.85) with genome size; the smallest genome, represented by *D. ebraccatus*, had the lowest percentage of repeats and while the largest genome of *D. (H.) versicolor* had the highest percentage of repeats. Despite the consistency between genome size and repeat content, some individual repeat families’ contributions varied widely between species. Most dramatically, LTRs were only 3.65% in the smallest genome but ranged between 13-22% in the larger genomes, suggesting LTR expansion drove the increased genome sizes. Similarly, the Tc1-IS630-Pogo family prevalence correlates strongly to genome size. Interestingly, the PiggyBac family of DNA transposons was only above 1% (2.14%) in *D. (H.) versicolor*, which may be relevant to further studies of this tetraploid species. Unclassified repeats are the largest category in the smallest genome of *D. ebraccatus*, warranting additional study.

### Mitochondrial phylogeny

Thirteen mitochondrial genomes from Hylidae were collected from NCBI and aligned to create a phylogenetic tree, along with *Xenopus tropicalis* as the outgroup (Figure 2). Our *D. (H.) chrysocelis* mitochondrial genome groups most closely to its congener, *D. (H.) versicolor*, as anticipated by previous findings indicating a close relationship between these two species. Other *Dryophytes* and *Hyla* species cluster in patterns recapitulating known relationships, as do the additional hylid species.

**Figure 2.**
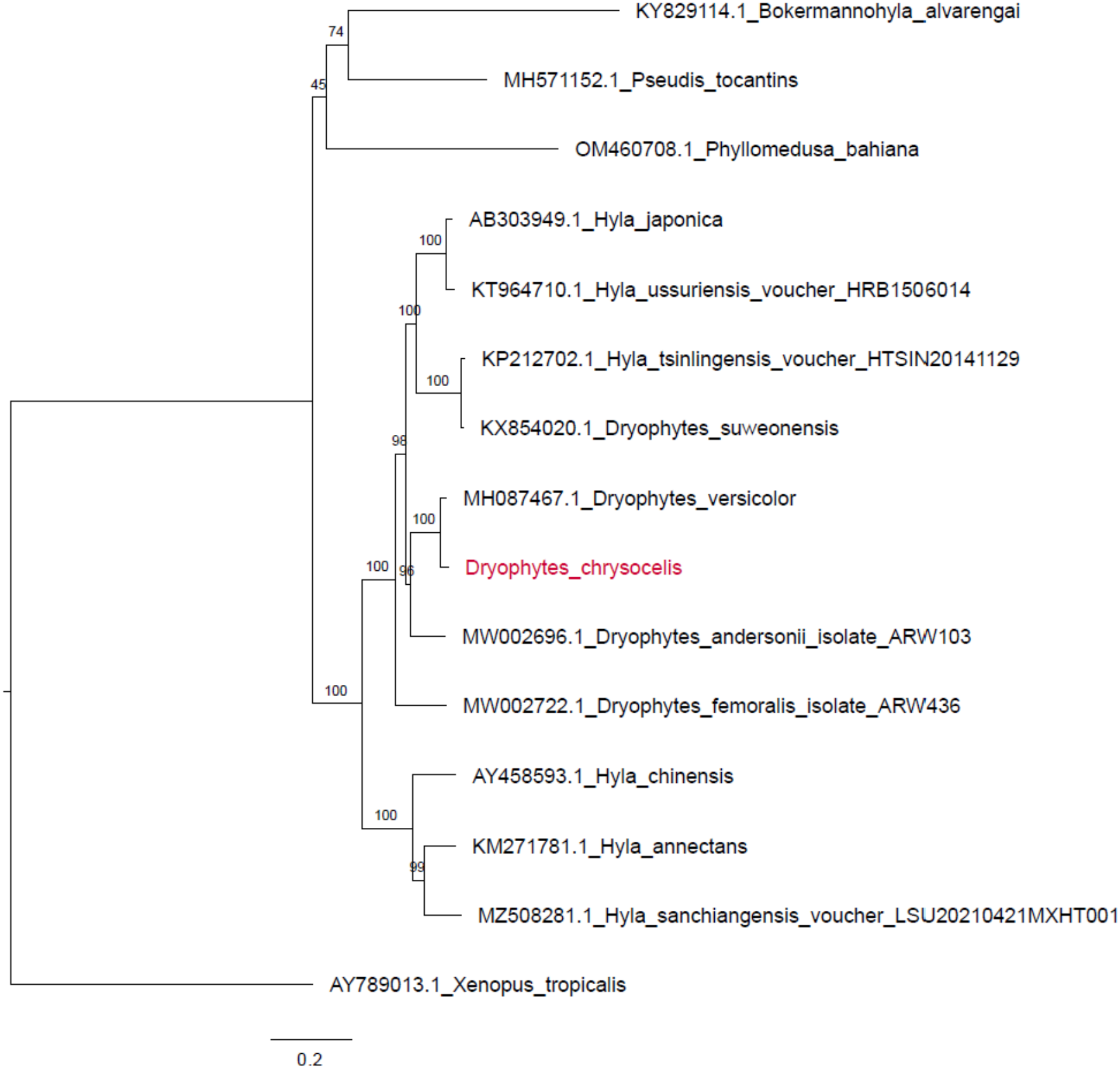
Phylogenetic relationships between all available Family: Hylidae mitogenomes, rooted with *Xenopus tropicalis* and including closely allied *Phyllomedusa bahania* as outgroups.

### Annotation

*De novo* annotation yielded 22,686 predicted protein-coding genes. Protein BUSCO assessment indicated acceptable quality scores of 66.03% single copy presence along with 7.5% duplicates, 5.3% fragmented, and 21.2% missing. We applied the same pipeline to the other five Hylidae genomes (Table 3). *D. (H.) versicolor* had 28,541 predicted proteins with 44.02% single copy, 24.56% duplicates, 7.26% fragmented, and 24.17% missing. Thus, the completeness score (single copy plus duplicates) for the *Dryophytes (Hyla)* sister species were 73.53% and 68.58%, respectively, with a much higher duplicate proportion in the tetraploid species. Single copy and duplicate values, respectively, for the other species were as follows: 58.15 and 11.67% for *P. crucifer*, 62.81 and 9.67% for *P. regilla*, 70.96 and 11.58% for *D. ebraccatus*, and 60.87 and 8.59% for *Hyla sarda*. Thus, the five diploid species had duplicate copy values ranging from 7.50 to 11.67%, while the tetraploid species had over twice the percentage of duplicates as the other sampled species at 24.56%.

**Table 3.**
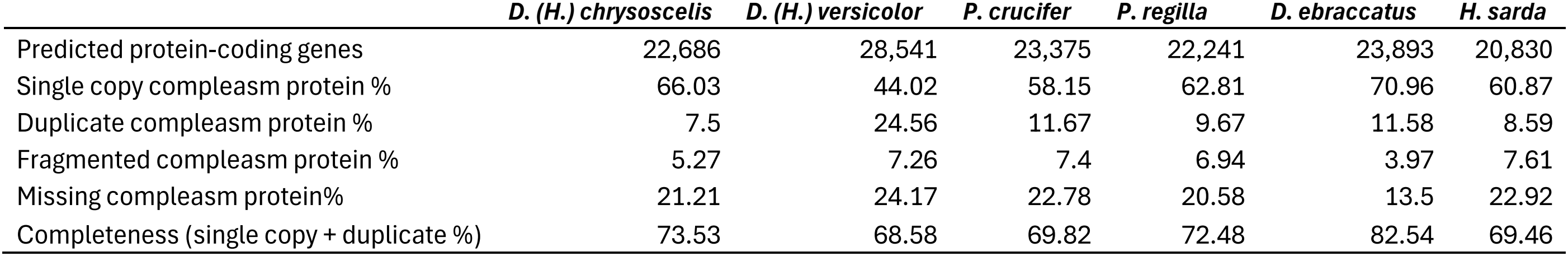
Gene counts and compleasm protein completeness results for Cope’s gray treefrog (*Dryophytes (H.) chrysoscelis*), the eastern gray treefrog (*Dryophytes (H.) versicolor*), the spring peeper (*Pseudacris crucifer*), the Pacific treefrog (*Pseudacris regilla),* the hourglass treefrog (*Dendropsophus ebraccatus*), and), the Sardinian treefrog (*Hyla sarda*). *D. ebraccatus* was analyzed with the same pipeline despite already having annotations on NCBI in order to provide a direct comparison with the other species.

|  | ***D. (H.) chrysoscelis*** | ***D. (H.) versicolor*** | ***P. crucifer*** | ***P. regilla*** | ***D. ebraccatus*** | ***H. sarda*** |
|---|---|---|---|---|---|---|
| Predicted protein-coding genes | 22,686 | 28,541 | 23,375 | 22,241 | 23,893 | 20,830 |
| Single copy compleasm protein % | 66.03 | 44.02 | 58.15 | 62.81 | 70.96 | 60.87 |
| Duplicate compleasm protein % | 7.5 | 24.56 | 11.67 | 9.67 | 11.58 | 8.59 |
| Fragmented compleasm protein % | 5.27 | 7.26 | 7.4 | 6.94 | 3.97 | 7.61 |
| Missing compleasm protein% | 21.21 | 24.17 | 22.78 | 20.58 | 13.5 | 22.92 |
| Completeness (single copy + duplicate %) | 73.53 | 68.58 | 69.82 | 72.48 | 82.54 | 69.46 |

### PacBio Iso-Seq transcriptomes

In addition to the genome assembly for *D. (H.) chrysoscelis*, we also generated PacBio Iso-Seq transcriptomes for *D. (H.) chrysoscelis* and *D. (H.) versicolor*. After the application of the PacBio Iso-Seq pipeline and CD-HIT, the transcriptomes contained 107,128 sequences and 104,683 sequences, respectively, with BUSCO completion scores of 92.7% and 91.2%. The fact that the transcriptomes were approximately the same size (with approximately the same completion percentages for both single copy and duplicated BUSCOs) mirrors the similarity in genome assembly size.

### Conclusions

This is the first *D. (H.) chrysoscelis* genome assembly, and only the sixth contig-level genome assembly in the Hylidae family. The completeness and quality of this assembly is comparable to the other publicly available Hylidae genomes. The combination of this genome assembly with the long-read transcriptomes of *D. (H.) chrysoscelis and D. (H.) versicolor* will increase the utility of this species complex as a model system.

Of particular interest is the difference in genome size between these two closely related sister species. Previous karyotyping has repeatedly established the tetraploid status of *D. (H.) versicolor* (Bogart & Wasserman, 1972; Bogart 1980; Schmid et al., 2018; Bogart et al., 2020) and estimates from multiple studies suggest that polyploidization occurred relatively recently. The most recent study estimates that whole genome duplication leading to *D. (H.) versicolor* occurred less than 3 million years ago (range 100,000 – 2,960,000 years ago) (Ralin et al., 1983; Booker et al., 2022). Given how recently whole genome duplication occurred, it is perhaps surprising that analyses at both the genome and transcriptome levels indicated that the genome size of *D. (H.) versicolor* is nowhere near double the genome size of *D. (H.) chrysoscelis*. The genomes were 5.3 Gb (tetraploid) and 4.0 Gb (diploid), while the transcriptomes were nearly identical in size. It is possible that some duplication in *D. (H.) versicolor* was masked by collapsing of similar sequences, given evidence suggesting that *D. (H.) versicolor* is the product of an autopolyploidization (Booker et al., 2022). Nonetheless, the similar genome sizes likely point to substantial rediploidization in this recently derived polyploid.

This species complex could also provide insight into transposable element evolution, which is intimately connected to genome size evolution. Recent analysis found that several TE families are associated with larger genome size in anurans, particularly L1/CIN4, Ty1/Copia, Ty3/DIRS1, and hobo-Activator (Rubio et al., 2026). In the present analysis, the proportion of L1/CIN4 across all six species was relatively consistent (between 1.75 and 3.82%). Ty1/Copia and Ty3/DIRS1 were not present above 1% in any species. However, hobo-Activator was present at a higher percentage in both *Dryophytes (Hyla)* species relative to the other four taxa, and was particularly highly represented in *D. (H.) versicolor*. *Dryophytes (H.) versicolor* was also the only species with greater than 1% PiggyBac content. Both hobo-Activator and PiggyBac have been shown to be associated with the larval development time in anurans (Rubio et al., 2026). Rubio et al. (2026) suggested that the larval period constrains these two types of TEs (among others); it is possible that the recent polyploidization of *D. (H.) versicolor* has affected these dynamics. Finally, all six species had at least 8% Tc1-IS630-Pogo, with a strong correlation to genome size. Tc1-IS630-Pogo is a recently described transposon found across eukaryotes that has been “domesticated” multiple times in vertebrates (Gao et al., 2020). A “domesticated” transposon is one that has been repurposed as a functional gene by the host (Jangam et al., 2017). Future study of TE content in the gray treefrog species complex could provide insight into whether this increased Tc1-IS630-Pogo content in Hylidae represents another domestication event in vertebrates.

The gray treefrog species complex is a model for studying polyploidy, sexual selection, behavior, ecology, and physiology. The genome resources provided here stand to provide additional insight into mechanisms and processes underlying such studies.

## Data availability

Supplementary File S1 provides detailed descriptions of the computational steps outlined in the methods. Supplementary File S2 contains the transposon family database generated from RepeatModeler2. Supplementary File S3 contains the gene annotations in GFF format. Sequence data for the whole genome and mitogenome assemblies are deposited in GenBank under NCBI BioProject PRJNA1541434. PacBio Iso-Seq transcriptomes are also available under NCBI BioProject PRJNA1541434 (BioSample IDs SAMN64066474 and SAMN64066475).

## Acknowledgments

We thank the Mississippi Department of Wildlife, Fisheries, and Parks and the Virginia Department of Wildlife Resources for granting permission to collect data. We also thank Sam Speir for constructing the range map for the study species and assistance with data collection.

## Author contributions

AMW performed analyses and wrote and edited the manuscript. SLB wrote and edited the manuscript. CJL collected tissue samples and vocal recordings and wrote and edited the manuscript. EN assisted with tissue collection and writing and performed vocal analyses and construction of Figure 1. CF performed analyses and wrote and edited the manuscript. All authors have read and approved the manuscript prior to submission.

