## Supplemental File S1 for "Whole genome sequence of Cope’s Gray Treefrog, *Dryophytes (Hyla) chrysoscelis*"

Hyla chrysoscelis


### Hyla chrysoscelis

#### 2025-04-01

Genome assembly of frog Hyla chrysoscelis, for Susan Balenger

### Basecall

```
# the 5.0.0 model gives consistently higher Q values than the 5.2.0 model
~/Desktop/dorado-1.0.0-linux-x64/bin/dorado basecaller sup@v5.0.0,5mC_5hmC,6mA Balenger_frog_4-7-25 -r --min-qscore 10 --emit-moves > Balenger_frog_4-7-25.em.bam
```

### Correct (not performed)

```
# NOT USED. Resulted in too few passed reads.
export PYTORCH_CUDA_ALLOC_CONF=expandable_segments:True
~/Desktop/dorado-1.0.0-linux-x64/bin/dorado correct --infer-threads 1 Balenger_frog_4-7-25.fq > Balenger_frog_4-7-25.corr.fasta
```

### Assemble

##### Flye

```
(base) cfaulk@ahl02 [/home/faulkc/cfaulk/frog] % cat flye.corr.sh 
#!/bin/bash -l
#SBATCH -A faulkc
#SBATCH --time=24:00:00
#SBATCH -p msibigmem
#SBATCH --ntasks=128
#SBATCH --mem=1995g
#SBATCH --mail-type=ALL
#SBATCH --mail-user=cfaulk@umn.edu

cd /home/faulkc/cfaulk/frog/
flye --nano-hq frog_total.fasta --out-dir flye-hq-corr --threads 128
```

##### hifiasm

```
git clone https://github.com/chhylp123/hifiasm
cd hifiasm && make

(base) cfaulk@ahl03 [/home/faulkc/cfaulk/doberman] % cat hifiasm.corr.sh 
#!/bin/bash -l
#SBATCH -A faulkc
#SBATCH --time=24:00:00
#SBATCH -p msibigmem
#SBATCH --ntasks=128
#SBATCH --mem=1995g
#SBATCH --mail-type=ALL
#SBATCH --mail-user=cfaulk@umn.edu

cd /home/faulkc/cfaulk/frog
/users/3/cfaulk/miniforge3/bin/hifiasm --ont -o hifiasm-frog/frog.asm -t 128 frog-total.fasta
```

#### Purge\_dups

Purge\_dups was run to remove haplotigs and contig overlaps in a de
novo assembly based on read depth.

```
# Install
git clone https://github.com/dfguan/purge_dups.git
cd purge_dups/src && make -j 32

# Align the data to generate paf files
# minimap2 -x map-ont consensus.fasta $i | gzip -c - > $i.paf.gz
minimap2 -x map-ont -t 32 ../hifiasm-total/frog-total.asm.bp.p_ctg.fa ../frog-total.fq | pigz > frog-p1.paf.gz

# Produce stats and cutoffs file
./purge_dups/bin/pbcstat frog-p1.paf.gz
./purge_dups/bin/calcuts PB.stat > cutoffs 2>calcults.log

# Split consensus and self-align
./purge_dups/bin/split_fa ../hifiasm-total/frog-total.asm.bp.p_ctg.fa > frog-total.asm.bp.p_ctg.split.fa
minimap2 -xasm5 -DP frog-total.asm.bp.p_ctg.split.fa frog-total.asm.bp.p_ctg.split.fa -t 32 | gzip -c - > frog-total.asm.bp.p_ctg.split.self.paf.gz

# Purge dups and haplotigs
./purge_dups/bin/purge_dups -2 -T cutoffs -c PB.base.cov frog-total.asm.bp.p_ctg.split.self.paf.gz > dups.bed 2> purge_dups.log

# Get purged primary and haplotigs
./purge_dups/bin/get_seqs -e dups.bed ../hifiasm-total/frog-total.asm.bp.p_ctg.fa

# Generate histogram
./purge_dups/scripts/hist_plot.py -c cutoffs PB.stat PB.base.png
```

#### Scaffolding

```
# Install ntLink for scaffolding with gap-filling
mamba install -c bioconda -c conda-forge ntlink

# Run with 3 rounds
mkdir ntlink-purged
cd ntlink-purged
ln -s ../purged.fa
ln -s ../../../frog-total.fq 
ntLink_rounds run_rounds_gaps target=purged.fa reads=frog-total.fq k=32 w=100 t=32 rounds=3

# Split sequences by N to remove unfilled gaps
#awk '/^>/ {print $0; next} {gsub(/[nN]+/, "\n>contig_subseq" ++i "\n"); print}' purged.fa.k32.w100.z1000.ntLink.3rounds.fa > purged-linked-nogaps.fa
```

#### Foreign Contaminant Screen

```
# Required prior to NIH ubmission.
# FCS-adapt removes adapter and vector sequences

# Install
curl -LO https://github.com/ncbi/fcs/raw/main/dist/run_fcsadaptor.sh
chmod 755 run_fcsadaptor.sh
curl https://ftp.ncbi.nlm.nih.gov/genomes/TOOLS/FCS/releases/latest/fcs-adaptor.sif -Lo fcs-adaptor.sif
curl -LO https://github.com/ncbi/fcs/raw/main/dist/fcs.py

# Run
sudo ./run_fcsadaptor.sh --fasta-input ../purged.fa.k32.w100.z1000.ntLink.3rounds.fa --output-dir . --euk --container-engine singularity --image fcs-adaptor.sif

# Clean the genome
cat ../purged.fa.k32.w100.z1000.ntLink.3rounds.fa | sudo python3 fcs.py clean genome --action-report fcs_adaptor_report.txt --output clean.fasta --contam-fasta-out contam.fasta
```

#### QC and BUSCO

```
# Read stats
# Assembly-stats
https://github.com/sanger-pathogens/assembly-stats

# Compleasm
mamba create -n compleasm -c conda-forge -c bioconda compleasm
mamba activate compleasm
compleasm run -t 32 -l tetrapoda -L ~/Desktop/genomes/mb_downloads -a assembly.fasta -o compleasm-your-name
```

#### MitoHiFi

```
# Pull docker container
sudo docker pull ghcr.io/marcelauliano/mitohifi:master

# Run through singularity
singularity shell --bind /home/carrie/Desktop/frog-proc/MitoHiFi/:/MitoHiFi docker://ghcr.io/marcelauliano/mitohifi:master mitohifi.py -h
Singularity> findMitoReference.py --species "Dendropsophus ebraccatus" --outfolder . --min_length 14000
Singularity> mitohifi.py -r ../frog-total.fq -f NC_041426.1.fasta -g NC_041426.1.gb -t 32

# The "potential contigs" directory lists the contig containing mtDNA (contig_12841).
# Annotations were saved for submission to NCBI Assembly.
```

#### Mitochondrial phylogeny

```
# Install MAFFT and iqtree2

# Align
mafft --auto Hylidae_mtgenome.fasta > Hylidae_mtgenome.aln

# Tree
iqtree2 -s Hylidae_mtgenome.aln -B 1000

# Visualize with FigTree
```

#### Repeats

##### RepeatModeler

```
# Install Singularity
wget https://github.com/sylabs/singularity/releases/download/v4.1.4/singularity-ce_4.1.4-jammy_amd64.deb

# Install DFAM TEtools
curl -sSLO https://github.com/Dfam-consortium/TETools/raw/master/dfam-tetools.sh
chmod +x dfam-tetools.sh
./dfam-tetools.sh

# Build database
BuildDatabase -name rm-frog clean.fasta

# Run RepeatModeler
RepeatModeler -database rm-aPseRei -LTRStruct -threads 32
```

##### RepeatMasker

```
# Default library from DFAM
RepeatMasker -spec amphibia -s -pa 32 -xsmall -gff -e rmblast clean.fasta

# Custom library created with RepeatModeler2
RepeatMasker -lib rm-frog-families.fa -s -pa 32 -xsmall -gff -e rmblast clean.fasta
```

#### Align reads to final genomes

```
# Create modmapped bam
dorado aligner final-assemblies/clean.fasta Balenger_frog1.em.bam | samtools sort --threads 32 > Balenger_frog1.modmapped.bam ; samtools index Balenger_frog1.modmapped.bam
```

#### Methylation

```
# Modkit
~/Desktop/modkit_0.4.1/modkit pileup -t 32 --cpg --combine-strands --ref ../final-assemblies/clean.fasta ../Balenger_frog1.modmapped.bam Balenger_frog1.modmapped.bam.bed

# Summarize
for i in *.bed; do  awk -v file="$i" '$4=="m" {can+=$13; mod+=$12; oth+=$14; valid+=$10} END{print file "\tCpG canonical " (can/valid) "\tCpG methyl " (mod/valid) "\tCpG hydroxy " (oth/valid)}' $i >> methylation-summary.txt; done
```

#### GeMoMa Gene Annotation

Wiki

```
# Install dependency `mmseq`:
mamba install -c conda-forge -c bioconda mmseqs2

Installed version 1.8 [@Keilwagen:2018:GeMoMa_RNAseq; @Keilwagen:2016:GeMoMa] by downloading `.zip` file from [website](https://www.jstacs.de/index.php/GeMoMa#Requirements)

# Run vs Dendropsophus_ebraccatus annotations. 

java -Xmx50g -jar GeMoMa/GeMoMa-1.9.jar CLI GeMoMaPipeline threads=32 outdir=annotation GeMoMa.Score=ReAlign AnnotationFinalizer.r=NO o=true t=clean.fa i=Dendropsophus_ebraccatus a=GCF_027789765.1_aDenEbr1.pat_genomic.gff.gz g=GCF_027789765.1_aDenEbr1.pat_genomic.fna.gz

# Busco on protein mode:
compleasm download tetrapoda
compleasm protein -t 32 -l tetrapoda -L ~/Desktop/genomes/mb_downloads -p predicted_proteins.fasta -o compleasm-proteins
```
